# Wnt blockade eliminates *Lgr6*^+^ cells to render mammary tumors chemoresponsive

**DOI:** 10.64898/2026.12.09.772418

**Authors:** Jorge Almagro, Karin Hansson, E. Josue Ruiz, May Zaw Thin, Bakhya Shree Ganesan Bhuvaneswari, Jessica K. Nelson, Huafu Li, S Martina Parigi, Yuqi Tan, Ian Evans, Jonas Sjölund, Naomi J. Guppy, Emma Nye, Anastasia Mylona, Kristian Pietras, Ningning Li, Axel Behrens

**Author notes:** These authors contributed equally: Jorge Almagro, Karin Hansson.

## Abstract

Resistance to chemotherapy is a major clinical hurdle in breast cancer treatment. While intratumor heterogeneity drives treatment failure, the specific cell populations mediating resistance are not fully defined. Here, we demonstrate that established mammary tumors harbor a distinct subpopulation of *Lgr6*^+^ cancer cells that fuel tumor expansion and confer resistance to anthracycline chemotherapy. Genetic ablation of *Lgr6*^+^ cells reduces proliferation, sensitizes tumors to doxorubicin, and promotes regression of primary tumors and metastases. Mechanistically, *Lgr6*⁺ cells exhibit elevated canonical Wnt signaling, which, in collaboration with anthracyclines, induces expression of the drug efflux transporter *Abcb1,* thereby limiting intracellular drug retention and DNA damage. Pharmacological inhibition of Wnt signaling eliminates *Lgr6*^+^ cells and resensitizes tumors to chemotherapy. Together, these findings identify *Lgr6*^+^ cells as key mediators of chemoresistance and reveal targeting Wnt signaling as a strategy to overcome resistance and improve response to standard chemotherapy.

**One Sentence Summary:** A subpopulation of mammary cancer cells marked by Lgr6 expression and sensitive to Wnt inhibitors blocks response to first line chemotherapy through Wnt-mediated upregulation of a drug exporter

## INTRODUCTION

Breast cancer is the most common type of malignancy in women worldwide^1^. Although curable in 70-80% of cases if detected early, resistance to therapy and recurrence present a major clinical problem^2^. Intratumor heterogeneity decreases the long-term effectiveness of cancer therapy as tumor-intrinsic cellular diversity favors the selection of resistant phenotypes during cancer evolution^3,4^. Studies on cellular intratumor heterogeneity have reported the presence of cancer cells with stem-like properties that drive tumor growth and self-renewal^5^, as well as cells that play a key role in tumor progression including invasion, metastasis and poor response to therapy^6,7^. Recent studies have reported the presence of non-responsive cell subpopulations in mammary cancer^8,9^. Further mechanistic insights of resistance, as well as pharmacological avenues to enhance sensitivity to first line therapies, are imperative.

We have previously shown that the Leucine-rich repeat-containing G-protein coupled receptor 6 (LGR6) labels mammary progenitor cells that can initiate luminal tumors^10^. Similarly, *Lgr6*^+^ cells are a major cell of origin of carcinogen-induced cutaneous squamous cell carcinoma^11^. Moreover, LGR6 has been shown to be a marker of tumor-intrinsic cancer stem-like cells in lung adenocarcinoma^12^, skin squamous cell carcinoma^13^, ovarian cancer^14^, triple-negative breast cancer^15^, cervical cancer^16^, and colon cancer^17^.

LGR6 is a receptor of R-spondin (RSPO) involved in Wnt signal transduction and enhances canonical Wnt/β-catenin pathway activation^16^. In Wnt addicted colorectal tumors, Lgr6’s homologue Lgr5 acts as a marker of cancer stem cells that are required for tumor expansion and progression^18^. Unlike colorectal cancers with APC mutations and oncogenic hyperactivation of Wnt/β-catenin, mammary gland cancers including in the *MMTV-PyMT* breast cancer model, do not present gain of function mutations in Wnt transduction regulators. Hence, the role of Wnt in non-Wnt addicted cancers has not been explored in depth.

Anthracycline chemotherapy is currently a first-line treatment for triple-negative breast cancer and HR+/HER2− disease^19,20^. Here, we discovered that *Lgr6*^+^ *MMTV-PyMT* cancer cells impair response to anthracycline chemotherapy in mice. *Lgr6*^+^ cells are characterized by high activity of the canonical Wnt/β-catenin pathway. *MMTV-PyMT* organoids show reduced retention of anthracyclines intracellularly when exposed to WNT ligands. We discovered that Wnt ligands and anthracycline doxorubicin cooperate to induce the expression of drug exporter *Abcb1* and consequent anthracycline efflux. Inhibition of the Wnt/β-catenin pathway eliminates *Lgr6*^+^ cells and improves response to first line anthracycline chemotherapy, significantly impairing primary tumor growth *in vivo*. Our results highlight the importance of *Lgr6*^+^ cells in protecting tumors against chemotherapy and suggest Wnt inhibition as a means to sensitize anthracycline-refractory cancer cells.

## RESULTS

### *Lgr6^+^* cancer cells contribute to mammary tumor expansion

We had previously identified Lgr6 as a marker of the cell of origin of spontaneous mammary tumors driven by *MMTV-PyMT*^10^. Consistently, mice carrying *MMTV-PyMT* and the reporter allele *Lgr6-EGFP-IRES-CreERT2* (*PyMT/Lgr6*; **Fig. 1a**) presented incipient lesions highly enriched in EGFP-expressing cells at six weeks of age (**Supplementary Fig. 1a; Fig. 1b**). At 10 weeks, when large tumors have formed, a small subpopulation of *Lgr6*^+^ cells was still present in clusters at the margin of the tumor (**Fig. 1c**). These *Lgr6^+^* cells partially overlapped with Ki67^+^ proliferative cells at the tumor edge, while the tumor core was largely quiescent (**Supplementary Fig. 1b, c**). To investigate whether *Lgr6*^+^ cells contribute significantly to tumor expansion, we crossed *PyMT/Lgr6* mice with the tamoxifen-inducible lineage tracing model *Rosa26-LSL-tdTomato*, obtaining *PyMT/Lgr6/tdTomato* mice (**Fig. 1d**). Adult mice were injected with tamoxifen for two consecutive days to label *Lgr6*^+^ cells and their progeny. Two weeks later, rare *Lgr6*^+^ cells persisted, and significant regions of the tumor edge (an average of 17.39% of the tumor surface) were traced by tdTomato expression (**Fig. 1e, f**).

**Figure 1.**
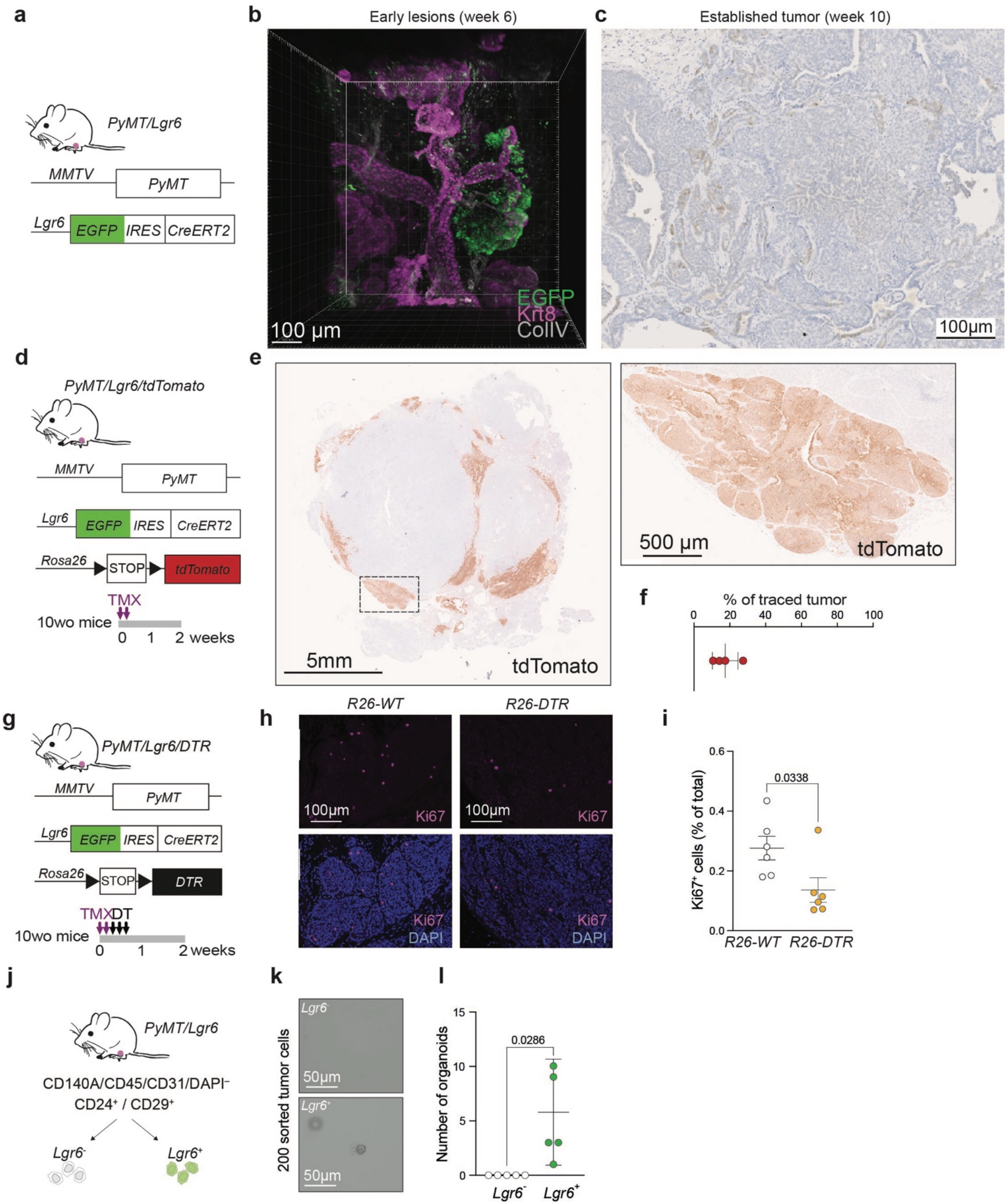
*Lgr6^+^* cancer cells contribute to mammary tumor expansion. **a**) Schematic overview of the alleles in *PyMT/Lgr6* mice. **b**) 3D immunofluorescence of mammary gland ducts (Krt8, magenta) bearing incipient tumors rich in Lgr6/EGFP^+^ cells. Extracellular matrix around adipocytes is labelled using an antibody against collagen IV (ColIV). Representative images of 3 biological replicates. **c**) Immunohistochemistry (IHC) of an *MMTV-PyMT* tumor from a 10 weeks old *PyMT/Lgr6* mouse. EGFP-expressing *Lgr6*^+^ cells. Representative image of 6 biological replicates. **d**) Schematic overview of the alleles in PyMT/Lgr6/tdTomato mice. **e, f**) IHC for tdTomato-expressing *Lgr6* progeny. Representative images of 4 biological replicates. Each dot in **f** represents a biological replicate. **g**) Schematic overview of the alleles in *PyMT/Lgr6/DTR* mice. **h, i**) IF of Ki67 in control and Lgr6-ablated tumors. Each dot in **i** represents one biological replicate (n = 6). Unpaired t-test. **j**) Overview of cell sorting strategy to separate *Lgr6*^-^ and *Lgr6*^+^ cells. **k**) Bright-field microscopy images of organoid formation assay. **l**) Quantification of organoid formation assay. Each dot in graph represents mean value from one independent experiment (n = 5). Unpaired t-test.

To further assess the functional contribution of *Lgr6*^+^ cells to tumor expansion we crossed *PyMT/Lgr6* mice with *Rosa26-Lox-stop-Lox-*diphtheria toxin receptor (DTR), generating *PyMT/Lgr6/DTR* mice (**Fig. 1g**). 10-week-old *PyMT/Lgr6/DTR* mice were treated with tamoxifen for two consecutive days to irreversibly induce the expression of DTR in *Lgr6*^+^ cells and then treated with diphtheria toxin (DT) for three days to ablate *Lgr6*^+^ cells (**Supplementary Fig. 1d, e**). Ki67^+^ proliferating cells were reduced in *Lgr6*^+^ cell-ablated tumors (**Fig. 1h, i**).

We next assessed the organoid forming capacity of *Lgr6^+^* cells. *Lgr6^+^* and *Lgr6*^-^ cells were isolated from established tumors by fluorescence-activated cell sorting (FACS), excluding stroma, immune, and non-viable DAPI^+^ cells and enriching for epithelial cells based on CD24 and CD29 expression (**Fig. 1j, Supplementary Fig. 1f**). Two hundred *Lgr6^+^* cells sorted into Matrigel™ efficiently formed tumor organoids, whereas the same number of *Lgr6^-^* cells failed to do so (**Fig. 1 k, l**).

Taken together, our results demonstrate that *MMTV-PyMT* mammary tumors contain a small subpopulation of *Lgr6^+^* cancer cells located at the proliferative tumor margin that actively drive tumor growth and contribute to tumor expansion.

### *Lgr6*^+^ cell elimination sensitizes *MMTV-PyMT* tumors to anthracycline chemotherapy

We next investigated whether *Lgr6*^+^ cells influence the response to chemotherapy. To this end, we combined *Lgr6*^+^ DTR-mediated cell ablation with weekly treatments of doxorubicin (**Fig. 2a**), an anthracycline commonly used as first line therapy in breast cancer patients. Mice with established tumors were divided into four groups: 1. Vehicle-treated *PyMT/Lgr6* (Vehicle); 2. Tamoxifen- and DT-treated *PyMT/Lgr6/DTR* (Ablation); 3. Tamoxifen-, DT-, and doxorubicin-treated *PyMT/Lgr6* (not containing the *Rosa26-LSL-DTR*; Doxorubicin); or 4. Tamoxifen-, DT- and doxorubicin-treated *PyMT/Lgr6/DTR* (Combo). While the vehicle-treated group progressed rapidly, *Lgr6*^+^ cell ablation or doxorubicin alone reduced the rate of tumor growth (**Fig. 2b** and **Supplementary Fig. 2a**). Combination treatment drastically reduced tumor volume, with no relapse observed during the experimental period (**Fig. 2b** and **Supplementary Fig. 2a**). Notably, tumor regression was observed in the Combo group, but only after the first dose of doxorubicin chemotherapy (day 8; **Supplementary Fig. 2b**), suggesting that the ablation of *Lgr6*^+^ cells sensitizes tumors to doxorubicin. At the endpoint, the combination treatment reduced the primary tumor mass significantly compared to all other groups (**Fig. 2c**). We classified each mouse in one of three groups depending on their response: ‘progression’ when tumors increased >10% in size from day 0 of treatment; ‘regression’ when tumor volume decreased >10%; and ‘elimination’ when no palpable tumors were present at the endpoint. *Lgr6*^+^ cell ablation or doxorubicin alone induced tumor regression in 33.33% (2/6) and 50% (4/8) of mice respectively, while 87.5% (7/8) of mice in the Combo group showed a regressive response, with 25% (2/8) achieving complete tumor elimination (**Fig. 2d**). *MMTV-PyMT* tumors spontaneously metastasize to lungs. Evaluation of the metastatic burden in lungs showed that, while *Lgr6*^+^ cell ablation or doxorubicin alone did not reduce the number of metastases, combining ablation and chemotherapy led to a striking reduction in the number of lung lesions (**Fig. 2e, f**).

**Figure 2.**
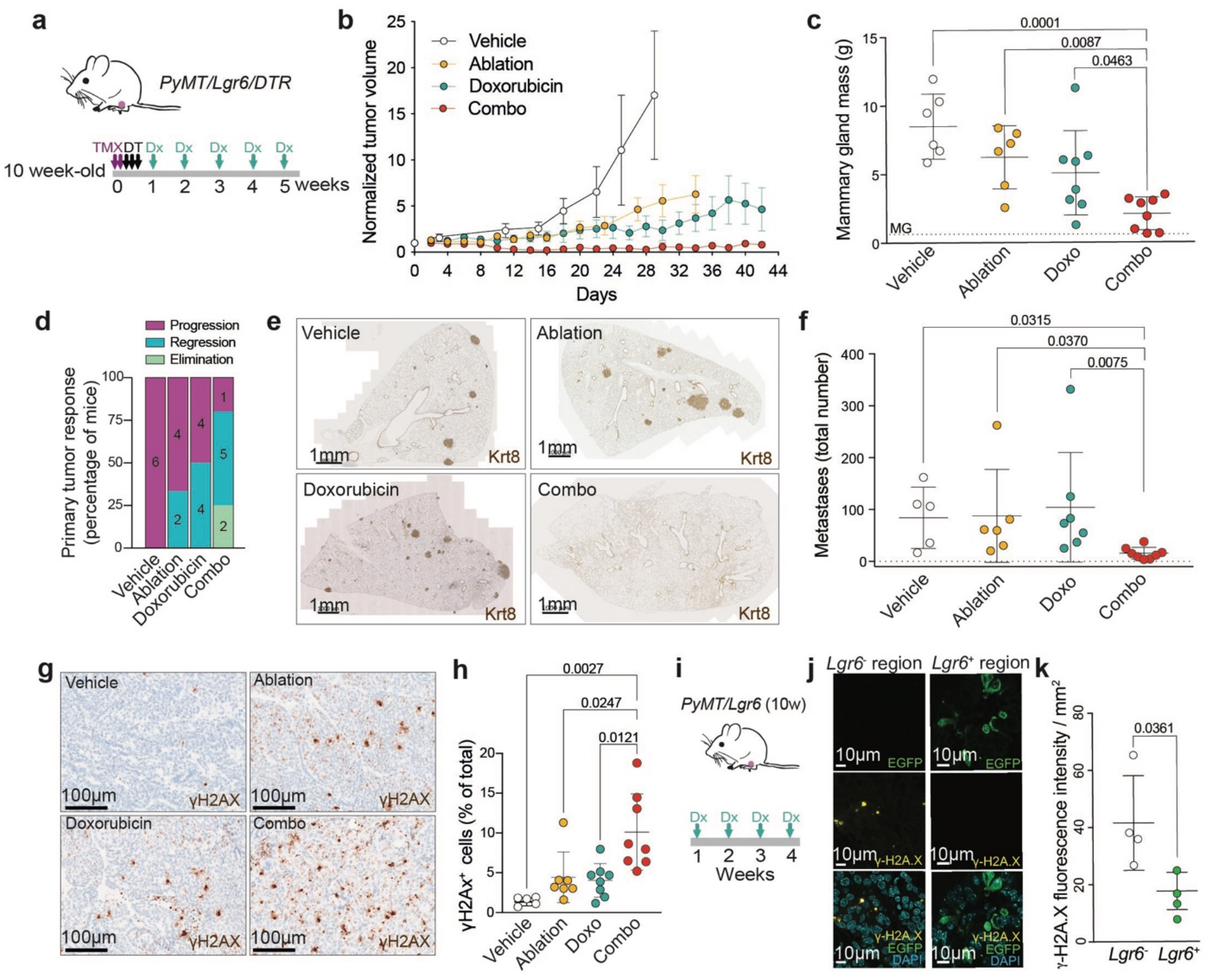
*Lgr6*^+^ cell elimination sensitizes *MMTV-PyMT* tumors to anthracycline chemotherapy. **a**) Schematic overview of the treatment schedule of *PyMT/Lgr6/DTR* mice. 100 µg/g tamoxifen (TMX), 12 ng/g diphtheria toxin (DT), 4 µg/g doxorubicin (Dx). **b**) Progression of tumor volume (normalized to initial measure at 10 weeks of age) in mice treated with vehicle, *Lgr6*^+^ cell ablation, doxorubicin, or *Lgr6*^+^ ablation and doxorubicin combined (combo), assessed by caliper measurement every 2 days. **c**) Total mammary gland mass at endpoint. Dotted line-MG represents average weight of a healthy mammary gland in a 14-week-old virgin FVB female mouse. Each dot represents one biological replicate, (n ≥ 6 per group). Two-way ANOVA. **d**) Analysis of primary tumor response. ‘Progression’ when tumors increased >10% in size from day 0 of treatment; ‘regression’ when tumor volume decreased >10%; and ‘elimination’ when no palpable tumors were present at the endpoint. **e**) IHC of lung lobes with metastases from animals that underwent the indicated treatments. Krt8 labels airways and mammary tumor cells. Representative images of at least 6 biological replicates per group. **f**) Quantification of total number of metastases performed by FLASH tissue clearing. Each point represents one biological replicate (n ≥ 5 per group). Two-way ANOVA. **g**) Representative IHC images of γ-H2AX (DNA damage) in tumors treated as indicated. **h**) Quantification of γ-H2AX IHC. Each dot represents one mouse (n ≥ 5 per group). Two-way ANOVA. **i**) Schematic overview of doxorubicin treatment schedule for *PyMT/Lgr6* mice. **j**) IF of EGFP (Lgr6), γ-H2AX (DNA damage), and DAPI (nuclei) in *Lgr6*^+^ and *Lgr6*^-^ areas from doxorubicin treated mice. **k**) Quantification of γ-H2AX IF in *Lgr6*^+^ and *Lgr6*^-^ regions. Each dot represents one biological replicate (n = 4). Unpaired t-test.

Anthracyclines are DNA intercalating agents that stabilize the Topoisomerase II-DNA complex and cause cytotoxic double-strand breaks^21^. We next assessed whether DNA damage in the tumor is affected by individual or combination treatments. Immunohistochemistry analysis of DNA damage marker γ-H2AX, to detect anthracycline-driven double-strand breaks, showed significantly more positive cells in the combination group compared to all other groups (**Fig. 2g, h**). To further investigate this, *PyMT/Lgr6* mice bearing established tumors were treated with 4 weekly doses of doxorubicin and collected their primary tumors on the fifth week (**Fig. 2i**). γ-H2AX was induced more potently in *Lgr6*^-^ areas compared to areas containing *Lgr6*^+^ cells (**Fig. 2j, k**), suggesting that *Lgr6*^+^ cells are less sensitive to doxorubicin-induced DNA damage. In line with our results obtained *in vivo*, *MMTV-PyMT* organoids treated with the anthracyclines doxorubicin or epirubicin showed increased sensitivity upon FACS-mediated elimination of *Lgr6*^+^ cells (**Supplementary Fig. 2c, d**).

Collectively, our data reveal that *Lgr6*^+^ cells limit sensitivity to anthracycline chemotherapy *in vivo*, and that ablating this population enhances treatment sensitivity, resulting in eradication of both primary tumors and metastases.

### Wnt reduces sensitivity to anthracyclines through the upregulation of the exporter *Abcb1*

LGR6 is a membrane protein that binds to R-spondins 1-4 and inhibits the Frizzled inhibitor Rnf43/Znrf3, thereby positively regulating Wnt transduction and activation of the canonical Wnt-β-catenin pathway^22^ (**Fig. 3a**). Given this role, we assessed whether *Lgr6*^+^ cells exhibit activation of the canonical Wnt signaling. Bulk RNA sequencing of sorted *Lgr6*^-^ and *Lgr6*^+^ cells revealed enrichment of Wnt/β-catenin pathway genes in Lgr6+ cells, as determined by Gene Set Enrichment Analysis (**Fig. 3b**).

**Figure 3.**
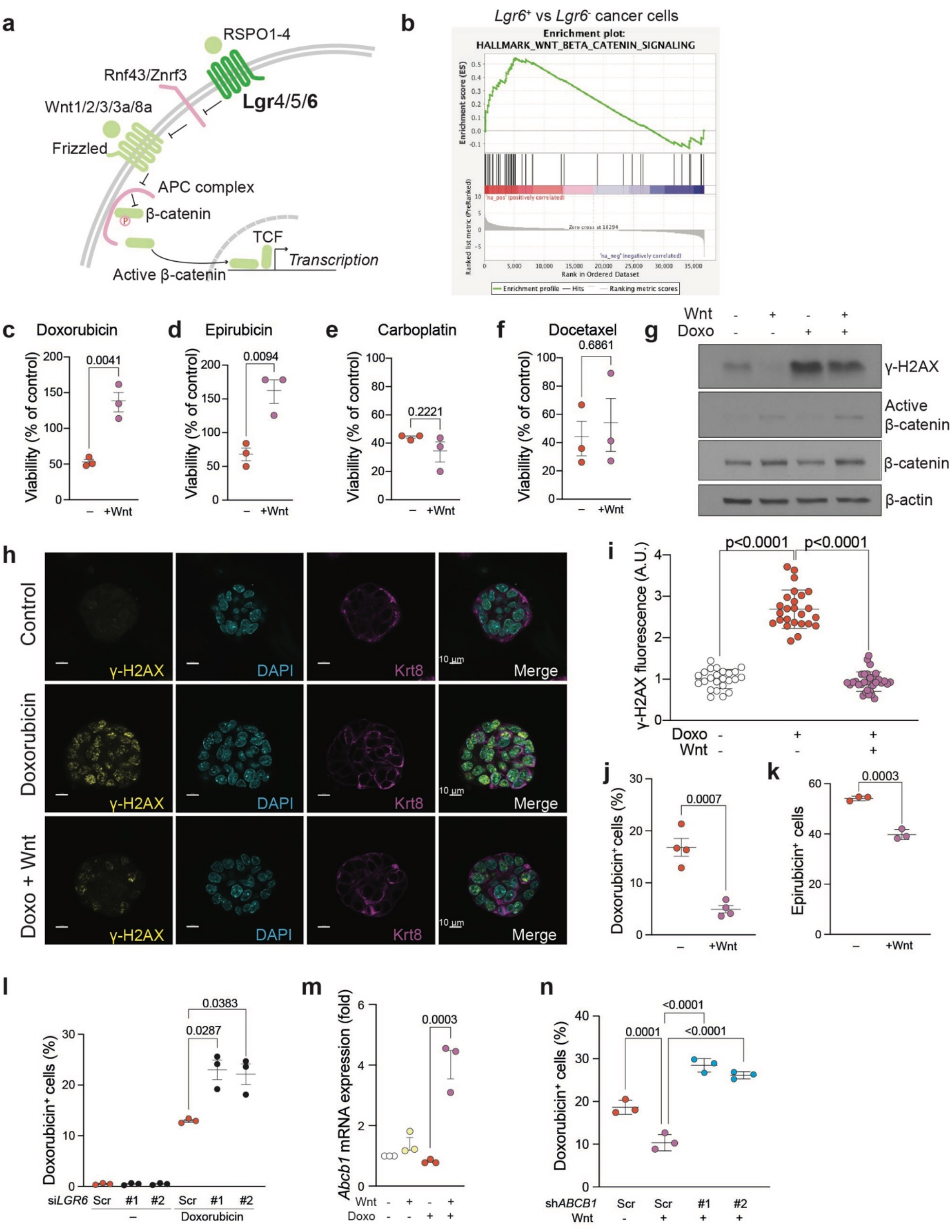
Wnt blocks sensitivity to anthracyclines through the upregulation of exporter *Abcb1*. **a**) Schematic of signal transduction of canonical Wnt indicating the role of LGR6 as a positive regulator of canonical Wnt transduction. Negative regulators in pink/red and positive regulators in green. **b**) Gene Set Enrichment Analysis (GSEA) of Wnt-β-catenin signaling based on bulk RNA sequencing of *Lgr6*^+^ and *Lgr6*^-^ cells sorted from *MMTV-PyMT* tumors. **c-f**) Cell viability (CellTiter-Glo) of *MMTV-PyMT* organoids treated with doxorubicin (**c**), epirubicin (**d**), carboplatin (**e**), or docetaxel (**f**) in the absence or presence of WNT3A and RSPO1 conditioned media (+Wnt). Each point represents a biological replicate (n = 3 per group). Unpaired t-test. **g**) Western Blotting of γ-H2AX (DNA damage), active β-catenin, total β-catenin and β-actin (loading control) in lysate from *MMTV-PyMT* organoids treated with 0.5 µM doxorubicin in the absence or presence of WNT3A and RSPO1 conditioned media (+Wnt) for 24h. Representative image of 3 independent experiments. **h**) IF of γ-H2AX, DAPI (nuclei) and keratin-8 (Krt8) of *MMTV-PyMT* organoids treated with 0.5 µM doxorubicin in the absence or presence of WNT3A and RSPO1 conditioned media (Wnt) for 24h. **i**) Quantification of γ-H2AX fluorescence intensity. Each dot represents a single organoid (n ≥ 24 per group). Two-way ANOVA. **j, k**) Quantification of intracellular doxorubicin by flow cytometry in *MMTV-PyMT* organoids after 2h of the indicated chemotherapy in the absence or presence of WNT3A and RSPO1 conditioned media (+Wnt). Each dot represents an independent experiment (n ≥ 3). Unpaired t-test. **l**) Quantification of intracellular doxorubicin by flow cytometry after 48h treatment with scramble siRNA (control) or siRNAs targeting *LGR6* and 2h treatment with chemotherapy in MCF-7 cells. Each dot represents a biological replicate (n = 3). Results were consistent in 3 independent experiments. Two-way ANOVA. **m**) mRNA levels of *Abcb1* quantified by qPCR in *MMTV-PyMT* organoids treated with WNT3A and RSPO1 conditioned media (Wnt), doxorubicin, or both for 2h. Each dot represents an independent experiment (n = 3). Two-way ANOVA. **n**) Quantification of intracellular doxorubicin by flow cytometry after 48h of treatment with scramble shRNA (control) or shRNAs targeting *ABCB1* and 2h of doxorubicin in MCF-7 cells. Each dot represents an independent experiment (n = 3). Two-way ANOVA.

To investigate the potential link between Wnt signaling activation and anthracycline sensitivity, we established *MMTV-PyMT* organoids. We treated organoids with the anthracyclines doxorubicin and epirubicin, the DNA cross-linking agent carboplatin, and the microtubule inhibitor docetaxel, in the presence or absence of WNT3A and RSPO1 conditioned media (soluble activators of canonical Wnt signaling, hereafter referred to as ‘Wnt agonists’) and assessed viability using an ATP-based CellTiter-Glo assay. Wnt activation selectively reduced sensitivity to doxorubicin (**Fig. 3c**) and epirubicin (**Fig. 3d**), but not to carboplatin (**Fig. 3e**) or docetaxel (**Fig. 3f**). This effect was not caused by Wnt-induced quiescence^23^, as organoids formed more efficiently in media containing Wnt agonists (**Supplementary Fig. 3a, b)**. Addition of Wnt agonists reduced doxorubicin-induced DNA damage detected by γ-H2AX in doxorubicin-treated organoids, as seen by Western Blotting (**Fig. 3g**) and immunofluorescence (**Fig. 3h, i**). Interestingly, in the absence of doxorubicin, the basal γ-H2AX signal detected by Western Blotting was also reduced by Wnt stimulation, suggesting that, in breast cancer organoids, Wnt is involved in basal DNA repair as previously described^24^, independently of chemotherapy-induced damage (**Fig. 3g**).

We next investigated whether Wnt signaling modulates intracellular drug accumulation. Intracellular anthracycline levels were quantified by flow cytometry, taking advantage of their intrinsic fluorescence^25^ (**Supplementary Fig. 3c**). Tumor organoids cultured in the presence of Wnt agonists accumulated significantly less intracellular doxorubicin (**Fig. 3j**) and epirubicin (**Fig. 3k**). Importantly, silencing *Lgr6* with small interfering RNAs (siRNA) increased levels of intracellular doxorubicin (**Fig. 3l, Supplementary Fig. 3d**). These results indicate that Lgr6 and WNT signaling limit anthracycline accumulation in tumor cells.

Anthracyclines doxorubicin and epirubicin exit the cell via ATP binding cassette (ABC) transporters and upregulation of ABC transporters have been shown to contribute to chemoresistance by increasing the efflux of chemotherapeutic agents^26–29^. We therefore assessed the expression of ABC transporter *Abcb1* following doxorubicin treatment with or without Wnt agonists and found that combined treatment with Wnt agonists and doxorubicin or epirubicin, but not carboplatin or docetaxel, induces its expression in tumor organoids (**Fig. 3m**, **Supplementary Fig. 3e**). Importantly, shRNA-mediated knockdown of *ABCB1* reversed the Wnt-dependent reduction in intracellular retention of doxorubicin (**Fig. 3n**) and epirubicin (**Supplementary Fig. 3f**).

Thus Lgr6 and WNT reduce chemosensitivity to anthracyclines by impairing intracellular drug retention mediated by the upregulation of efflux transporter *Abcb1*.

### Wnt inhibition improves response to doxorubicin chemotherapy

We hypothesized that the Wnt pathway represents a therapeutic vulnerability that could be exploited to overcome refractoriness to anthracycline chemotherapy. To test this, we combined doxorubicin treatment with the tankyrase 1/2 inhibitor AZ6102, a known antagonist of canonical Wnt signaling^30^. Combination treatment increased DNA damage (**Fig. 4a, b**) compared to single agent treatment. Moreover, the combination significantly reduced cell viability, as measured by incorporation of propidium iodide (PI) staining and flow cytometry (**Fig. 4c**) and quantification of ATP by CellTiter-Glo assay (**Fig. 4d**).

**Figure 4.**
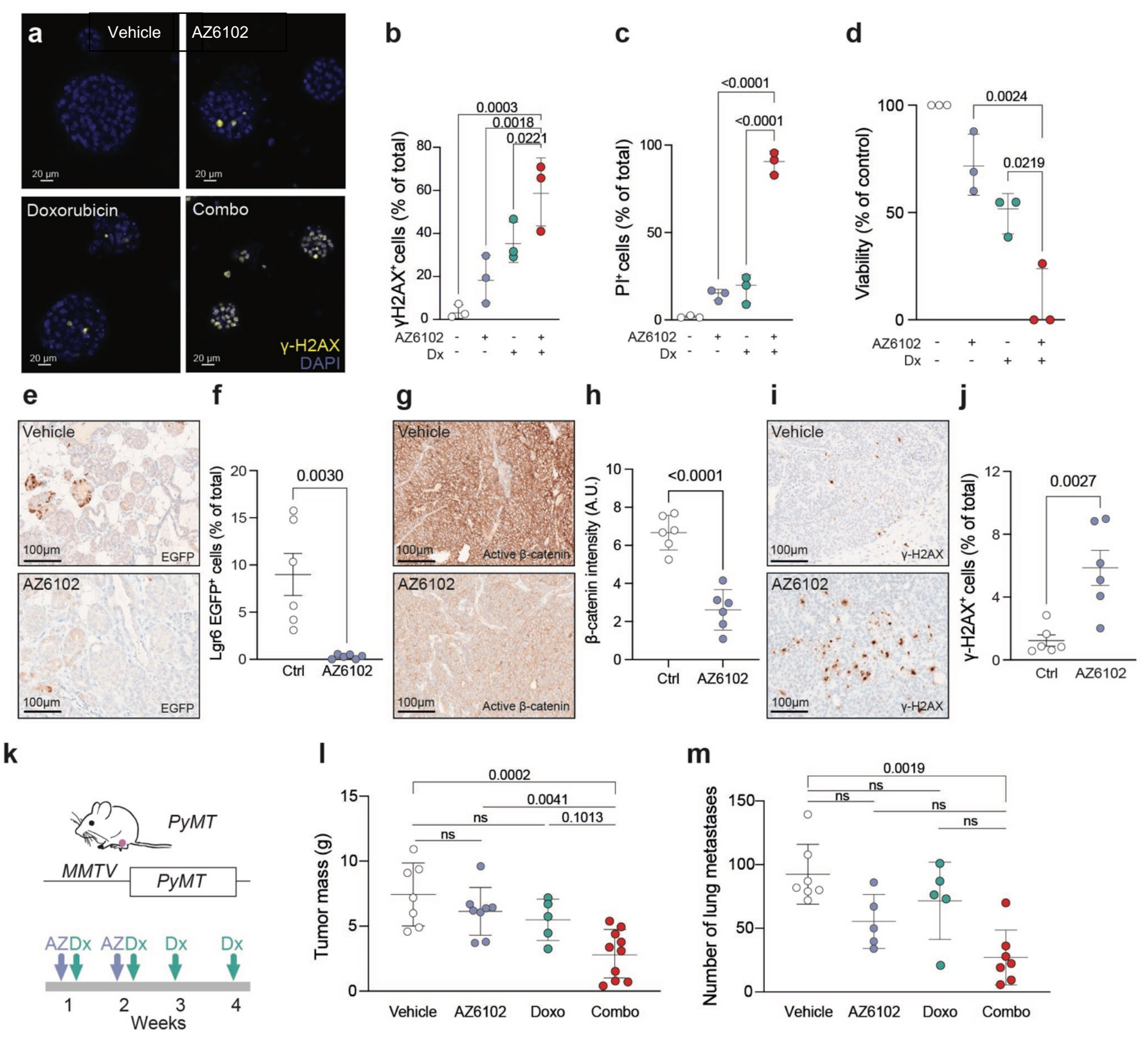
Wnt blockade improves response to first line doxorubicin. **a**-**b**) IF and quantification of γ-H2AX (DNA damage) in *MMTV-PyMT* organoids 24h after the indicated treatment. AZ6102 1µM; Doxorubicin 50 nM. Each dot represents an independent experiment (n = 3). Two-way ANOVA. **c**) Quantification of PI^+^ cells treated as indicated. Each dot represents an independent experiment, (n = 3). Two-way ANOVA. **d**) Cell viability (CellTiter-Glo) of *MMTV-PyMT* organoids treated as indicated Each dot represents an independent experiment, (n = 3). Two-way ANOVA. **e-j**) IHC and quantification of EGFP (*Lgr6*^+^ cells; **e**, **f**) active β-catenin (**g**, **h**) and γ-H2AX (**i**, **j**) in tumors treated as indicated. Each dot represents one biological replicate, (n = 6). Unpaired t-tests. **k**) Schematic overview of treatment regimen with AZ6102 (AZ) and doxorubicin (Dx) in *MMTV-PyMT* mice. **l**) Tumor mass at endpoint. Each dot represents one biological replicate (n ≥ 5 per group). Two-way ANOVA. **m**) Total number of lung metastases at endpoint. Each dot represents one biological replicate (n ≥ 5 per group). Two-way ANOVA.

To investigate the effect of combining Wnt inhibition with anthracycline treatment *in vivo*, we developed a treatment regimen using Tankyrase inhibitor AZ6102 *in vivo* to test its effect on *Lgr6*^+^ cells and on the tumor’s response to anthracycline chemotherapy. A low dose of 25 mg/kg AZ6102 for two consecutive weeks (**Supplementary Fig. 4a, b**), did not cause significant changes in tumor volume (**Supplementary Fig. 4c**), and was well-tolerated in *PyMT/Lgr6* mice without any apparent weight loss (**Supplementary Fig. 4d**). *MMTV-PyMT* mice were divided into four groups: Vehicle, AZ6102 (two weekly doses of AZ6102), doxorubicin (four weekly doses of doxorubicin), or combination. AZ6102 treatment dramatically reduced the numbers of *Lgr6*^+^ cells (**Fig. 4e, f**), and significantly reduced the levels of active β-catenin (**Fig. 4g, h**). Interestingly, AZ6102 also increased DNA damage marker as judged by γ-H2AX abundance (**Fig. 4i, j**). At the endpoint, whereas neither AZ6102 or doxorubicin single agent treatment led to a significant reduction in tumor mass, combination treatment had a profound effect (**Fig. 4k, l**). Strikingly, the combination treatment also resulted in a significant reduction in the number of lung metastases in comparison to the vehicle control, while single agent treatments did not have an effect (**Fig. 4m**).

In conclusion, while a well-tolerated dose of the Wnt inhibitor AZ6102 does not significantly impair tumor growth as a monotherapy, it was sufficient to eliminate *Lgr6*^+^ cells and reduced canonical Wnt, consequently sensitizing tumors to doxorubicin chemotherapy.

## DISCUSSION

Tumors are composed of heterogeneous cancer cells that evolve through mutational and epigenetic avenues^31,32^ and natural selection events^33^. Here, we show that *MMTV-PyMT* mammary tumors contain a rare subpopulation of *Lgr6*^+^ cancer cells that actively contribute to tumor expansion and are refractory to anthracycline chemotherapy. Using *MMTV-PyMT* organoids, we demonstrate that in the presence of anthracyclines, Wnt signaling induces the upregulation of the drug exporter *Abcb1* to promote efflux of anthracyclines. Importantly, *in vivo*, Wnt inhibitor treatment increases the efficacy of anthracycline chemotherapy.

The Wnt pathway is an embryonic and adult stem cell signaling cascade which is often upregulated in cancer stem-like cells^34^. In addition, Wnt signaling has been described to drive chemotherapy resistance by inducing quiescence through epithelial-to-mesenchymal (EMT) transition in prostate cancer^35^, ferroptosis in gastric cancer^36^ and mitigating DNA damage *in vitro*^24^. In the pre-clinical breast cancer model we investigated, *Lgr6*^+^ cells are not quiescent and don’t upregulate expression of EMT genes (see RNAseq data). Instead, they contribute significantly to tumor expansion and yet remain unresponsive to anthracycline chemotherapy.

We suggest the use of Wnt inhibitors to eliminate these anthracycline refractory cells and improve response to first line chemotherapy. Wnt inhibitors have been proposed as therapeutic avenues for Wnt addicted cancers: malignancies with gain of function mutations in canonical Wnt regulators such as APC^37^, which depend on Wnt to sustain tumor progression. Conversely, breast cancers do not frequently harbor mutations in Wnt pathway regulators. Similarly, the application of Wnt inhibitors not with the goal of inducing direct tumor remission but rather to strike those Wnt-responsive subpopulations refractory to chemotherapy constitutes an unexpected therapeutic avenue with potential to improve first line neoadjuvant and adjuvant treatments.

We propose that combining Wnt pathway inhibitors with standard anthracycline chemotherapy represents a promising therapeutic strategy. In our model, administration of a low, well-tolerated dose of the tankyrase inhibitor AZ6102 effectively eliminates *Lgr6*^+^ cancer cells, enhances DNA damage, and significantly improves tumor response to doxorubicin, resulting in reduced primary and metastatic mammary tumors without inducing undesired side effects. Overall, our results illuminate promising avenues for oncology therapy, where strategic combination of targeted therapies and conventional chemotherapy can induce sensitivity and overcome resistance, eliminating recalcitrant tumors.

## MATERIALS AND METHODS

### Mice

All animal experiments were approved by the Animal Welfare and Ethical Review Body at The Francis Crick Institute and The Institute of Cancer Research, conforming to the UK Home Office regulations under the Animals (Scientific Procedures) Act 1986 including Amendment Regulations 2012. Genetically modified mice were described previously *MMTV-PyMT*^38^, *Lgr6-EGFP-IRES-CreERT2*^39^, and *Rosa26-LSL-DTR*^40^. All mice were housed in groups of up to 5 when possible, in individually ventilated cages at 21°C with access to food and water *ad libitum*. Mice were genotyped from ear punches using specific probes designed by Transnetyx® (Cordova, TN).

For lineage tracing of Lgr6^+^ cells, P70 female FVB/NJ mice with *MMTV-PyMT*, *Lgr6-EGFP-IRES-CreERT2*, and *Rosa26-LSL-tdTomato* received 100 µg/g tamoxifen (20 mg/mL) twice per day on two consecutive days. For ablating Lgr6^+^ cells, P70 female FVB/NJ mice with *MMTV-PyMT*, *Lgr6-EGFP-IRES-CreERT2*, and *Rosa26-LSL-DTR* alleles received 100 µg/g tamoxifen (20 mg/mL) twice per day on two consecutive days and 12 ng/g diphtheria toxin for three consecutive days after tamoxifen. All groups received tamoxifen and differed in their Rosa26 alleles to account for potential effects of tamoxifen on tumor growth. 4 µg/g doxorubicin was administered weekly for 5 weeks or until the maximum tumor burden authorized by the bioethical authority was reached (1.5 cm diameter). Tumor volume was monitored every two days by caliper measurement using the formula (L×W^2^)/2.

For doxorubicin and AZ6102 combination studies, doxorubicin was injected intraperitoneally once a week at 4 mg/kg. AZ6102 was injected intravenously once a week at 25 mg/kg.

### IHC and IF of tissues

Tissues were collected, fixed in 10% neutral buffered formalin (NBF) overnight, dehydrated in 70% (v/v) ethanol (Sigma-Aldrich) and embedded in paraffin. 4 µm sections were stained with hematoxylin-eosin by the Experimental Histopathology Laboratory at The Francis Crick Institute or Histopathology unit at The Institute of Cancer Research according to standard procedures. Immunohistochemistry (IHC) was performed by DAB staining (Vector laboratories) with a protocol according to manufacturer. For immunofluorescence (IF), tissue was processed as above and 4 µm paraffin sections were deparaffinized in Histo-Clear II (*National Diagnostics*), dehydrated in increasing concentrations of ethanol, epitopes recovered in 2.94 g/L tri-sodium citrate and 0.2 M HCl pH = 6 (citrate buffer) boiling for 15 minutes, and tissues blocked in 1% bovine serum albumin (BSA) and 5% fetal bovine serum (FBS) in PBS (IF blocking buffer). Whole mammary glands and lungs were stained and cleared using FLASH^41^ as described before. Antibodies and concentrations used (diluted in IF blocking buffer) for IHC and IF are specified in the figures and in Supplementary Table 1.

### Flow cytometry and FACS

For cell sorting for organoid formation assay, and sorting for RNAseq, single cell suspensions in phenol red-free DMEM/F12 (ThermoFisher) + 2% FBS (FBS; Gibco; FACS buffer; v/v) were stained with fluorophore conjugated antibodies for 30 min on ice, using concentrations recommended by manufacturer. All antibodies used are indicated in Supplementary Table 2. Cells were washed 3 times in FACS buffer and stained with 2 mg/mL DAPI (Merck) immediately prior to analysis or sorting. Analysis was performed in BD LSRFortessa™ analyzers. FACS was performed in BD FACSAria™ Fusion using 100 µm nozzle and gating strategy as indicated in figures and described below. Gating strategy to isolate luminal cancer cells was based on previously published research^42^. Briefly, single cells were selected based on forward and side scatter, cells of hematopoietic lineage, endothelial cells, and dead cells were discarded using antibodies against CD140A, CD45, CD31, and DAPI. Epithelial cells were enriched for by labelling with anti-CD24 and CD29 antibodies.

Anthracycline flux analysis was performed treating organoids or cells as indicated in figures and/or figure legends, resuspending in FACS buffer, and staining with DAPI prior to analysis in BD LSRFortessa™ analyzer. Anthracyclines have an excitation peak around 480 nm and emission at 590 nm. Cells were treated with doxorubicin (Sigma-Aldrich) or epirubicin (Selleckchem) at the concentrations indicated in the figure legends. Fluorescence minus one (FMO), single color controls and unstained controls were used for gating.

Cell death was evaluated by Propidium Iodide (PI) staining with flow cytometry analysis. Treated cells were dissociated to single cells and stained with 2% PI for 15 min in PBS with 2% FBS. The samples were run on a FACSymphony™ A5 flow cytometer (BD Biosciences).

All data was analyzed, and graphs generated in FlowJo™ 10 software.

### Organoid formation assay

Primary *MMTV-PyMT* tumor cells were isolated and sorted as described above (*Flow cytometry and FACS*) into 4°C 96-well plates containing 30 µL Matrigel™ disc per well. After sorting, Matrigel™ was polymerized at 37°C for 30 minutes and 100 µL mammary organoid media (see *Organoid isolation and culturing* below) added on top of disc. Images of organoids were acquired 5 days after sorting.

### IF of tumor organoids

Organoids were cultured in 1:1 Matrigel:media domes in 8 well chamber slides (Ibidi). Organoids were fixed in 5% NBF or 4% paraformaldehyde for 10-15 minutes and permeabilized using 0.3% Triton-X-100 in blocking buffer (1% BSA and 10% FBS) for 30 minutes. Antibodies used are specified in Supplementary Table 2.

### Organoid isolation and culturing

*MMTV-PyMT* organoids were established by physical disaggregation of mammary tumors using a gentleMACS™ Dissociator (Miltenyi) and enzymatic digestion in 3 mg/mL collagenase from *Clostridium histolyticum* (Merck) for 20 minutes at 37°C. Red blood cells were lysed in red blood cell lysis buffer (Sigma-Aldrich) for 1 minute on ice. Pellets were further digested in trypsin (Gibco) for 3 minutes at 37°C. Cells were passed through 100 µm and 40 µm pore filters and resuspended in Matrigel™. Matrigel™ domes were polymerized for 30 minutes at 37°C and media added covering domes. Mammary organoid defined media was adapted from a previous publication^43^. Media contained 50 ng/mL EGF (*PreProtech*), 100 ng/mL FGF (*Preprotech*), 4 µg/mL heparin (Sigma-Aldrich), 1x B27 (Gibco), 1x N2 (Gibco), 1% (v/v) penicillin/streptomycin (P/S; Gibco), and 10 mM HEPES (Gibco) in DMEM/F12 + GlutaMAX (Gibco). Wnt induction was performed in media as above containing 50% WNT3A conditioned media (CM) and 10% RSPO1 CM. The production of conditioned media was performed as described before^44,45^. Primary *MMTV-PyMT* organoids were maintained at standard culture conditions (37°C, 5% CO_2_ and 20% O_2_). Organoids were authenticated by genotyping using Transnetyx®. Organoids were passaged weekly by digesting Matrigel™ in TrypLE (Gibco).

### RNA sequencing and analysis

For RNAseq, 10,000 cells were sorted into 1.5 mL Eppendorf tubes containing 300 µL RNA extraction solution from miRCURY™ RNA Isolation Kit (Qiagen) and RNA extraction according to the manufacturer’s instructions. cDNA was synthesized from RNA extracted from *Lgr6*^+^ and *Lgr6*^-^ cells and sequenced in a HiSeq4000 (Illumina). Analysis/Raw reads were quality and adapter trimmed using cutadapt-1.9.1^46^ prior to alignment. Reads were then aligned and quantified using RSEM-1.3.0/STAR-2.5.2^47,48^ against the mouse genome GRCm38 and annotation release 86, both from Ensembl. FPKM (Fragments Per Kilobase Million) and TPM (Transcripts Per Kilobase Million) values were also generated using RSEM/STAR. Differential gene expression analysis was performed in R-3.5.1 (R Core Team, 2018) using the DESeq2^49^ package (version 1.20.0). Differential genes were selected using a 0.05 false-discovery rate (FDR) threshold. Normalization and variance-stabilizing transformation (VST) was applied on raw counts before performing principal component analysis and Euclidean distance-based clustering. Gene set enrichment Analysis (GSEA, version 3.0)^50^ was performed using Pre-ranked analysis. Gene lists were ranked using Wald statistic and the program was run with the classic scoring scheme. The gene sets used (C1 to C7 and H) were in their version 6.2. For heat maps, z-scores were computed on the variance-stabilizing transformation (VST) of the raw counts. Heat maps were made in R-3.5.1 using the ComplexHeatmap^51^ package (version 1.20.0).

### Quantitative RT-PCR

RNA was extracted using Qiagen RNeasy kit following the procedure provided by the manufacturer. Following RNA extraction, cDNA was synthesized using iScript™ (Biorad) following the procedure provided by the manufacturer. qPCR was performed using SYBR green kit (Applied Biosystems) following the procedure provided by the manufacturer. Oligonucleotides were designed using primer-BLAST and purchased from Sigma-Aldrich. Sequences are available in Supplementary Table 4.

### Drug formulations

Doxorubicin, epirubicin, and carboplatin were dissolved in H_2_O. Docetaxel and AZ6102 were dissolved in DMSO. For *in vivo* use, AZ6102 was diluted in 15% DMSO and 85% Sulfobutylether-β-cyclodextrin (SBECD). The drugs were administered at the concentrations indicated in figures and in the *Mice* section above.

### Western blotting

Cells were collected as pellets. For organoids, Matrigel™ was digested in TrypLE prior to collection. The pellets were resuspended and lysed in 1x (v/v) Cell Lysis Buffer (NEB). Lysates were centrifuged at 10,000 rpm for 30 minutes, pellets discarded, and supernatant mixed 4:1 v/v with 4x Laemmli Loading Buffer (BioRad) containing 10% β-mercaptoethanol (Sigma-Aldrich). Lysates were run in 10% polyacrylamide gels (Biorad), transferred to nitrocellulose membranes using a Trans-Blot Turbo (Biorad), incubated in primary antibodies at 4°C overnight rocking and in horseradish peroxidase-conjugated secondary antibodies. Antibodies used are indicated in Supplementary Table 2. Membranes were incubated in ECL (GE Healthcare) for 1 minute and developed using Hyperfilm™ ECL™ (GE Healthcare).

### siRNA and shRNA

siRNAs targeting LGR6 (Supplementary Table 3) were suspended in 1x siRNA buffer (Horizon) to a working concentration of 20 µM. The siRNA was added to MCF-7 cells plated in 24 well plates using RNAi max lipofectamine and incubated for 48 hours prior to downstream analysis. shRNAs targeting ABCB1 (TRCN0000059685 and TRCN0000059687) and non-targeting control (SHC002) were purchased from Sigma-Aldrich. The shRNA was transfected into MCF-7 cells using lipofectamine 3000 (Invitrogen) according to the manufacturer’s instructions and incubated for 48 hours prior to downstream analysis

### Cell viability assay

Cell viability was measured using CellTiter-Glo assay (Promega Corp.). For PyMT organoids, cells were seeded in triplicates in 5 µL Matrigel domes in 96 well plates in 100 µL organoid media. The cultures were allowed to form organoid structures for 72-96 hours before treatment. After treatment, 50 μL CellTiter-Glo reagent was added to each well, and the luminescence was measured using a Synergy2 (BioTek) or Tecan plate reader.

### Microscopy and image analysis

H&E, IF and IHC-labelled slides were imaged with Zeiss Axio Scan.Z1 slide scanner.

Image acquisition of fluorescently labelled organoids and FLASH-stained whole organs was performed in Zeiss LSM 780 Inverted Confocal Microscope. White-field images of organoid formation assay were acquired with Evos® microscope. Fluorescence images in figures were generated using Imaris 8.4 software. H&E, IF, and IHC images, as well as fluorescence intensity quantification of mm-scale tumor areas were performed using Zeiss Zen (blue edition). The total number of lung metastases was counted manually in Zeiss LSM 780 Inverted Confocal Microscope. Fluorescence intensity of labelled organoids or tissue was acquired using Fiji.

### Statistical analysis

Statistical analyses were performed using GraphPad Prism 9.2.0 or later. Two-sided unpaired t-test, two-way ANOVA, one-way ANOVA or Kruskal-Wallis tests were performed as indicated in the figure legends. Exact *p* values and values of n are indicated in the figures and figure legends.

## Acknowledgments

We are grateful to the members of the Behrens lab (ICR), Dr Fernanda Subtil (The Francis Crick Institute) and David Ng (The Rockefeller University) for valuable discussion. We thank Dr Sudeep Bhushal (Convergence Science Center) and Dr Nourdine Bah (The Francis Crick Institute) for technical assistance. We also thank the Biological Research, Experimental Histopathology, Flow Cytometry, and Advanced Imaging at The Francis Crick Institute, as well as the Biological Services Unit and Light Microscopy Facility at ICR for their support. We thank Dr Ioannis Roxanis and his team (Breast Cancer Now Toby Robins Research Centre Nina Barough Pathology Core Facility) for Pathology Support and thank Breast Cancer Now, working in partnership with Walk the Walk for supporting the work of this team.

## Author contributions

Conceptualization: JA, KH, AB

Methodology: JA, KH, EJR, MZT, BSGB, JKN, HL, NG, EN, JS, NL, AM

Investigation: JA, KH, EJR, MZT, BSGB, JKN, HL, MP, IE

Formal analysis: JA, YT, JS

Funding acquisition: JA, KH, JKN, AB

Project administration: AB Supervision: KP, NL, AB

Writing – original draft: JA, KH

Writing – review & editing: JA, KH, EJR, MZT, AB

## Data and materials availability

The data generated in this study are available within the article and its Supplementary Tables. Raw and processed data files from RNA sequencing generated by The Francis Crick Institute Bioinformatics and Biostatistics platform will be available at GEO repository GSE324771.

---

**Supplementary Figure 1.**
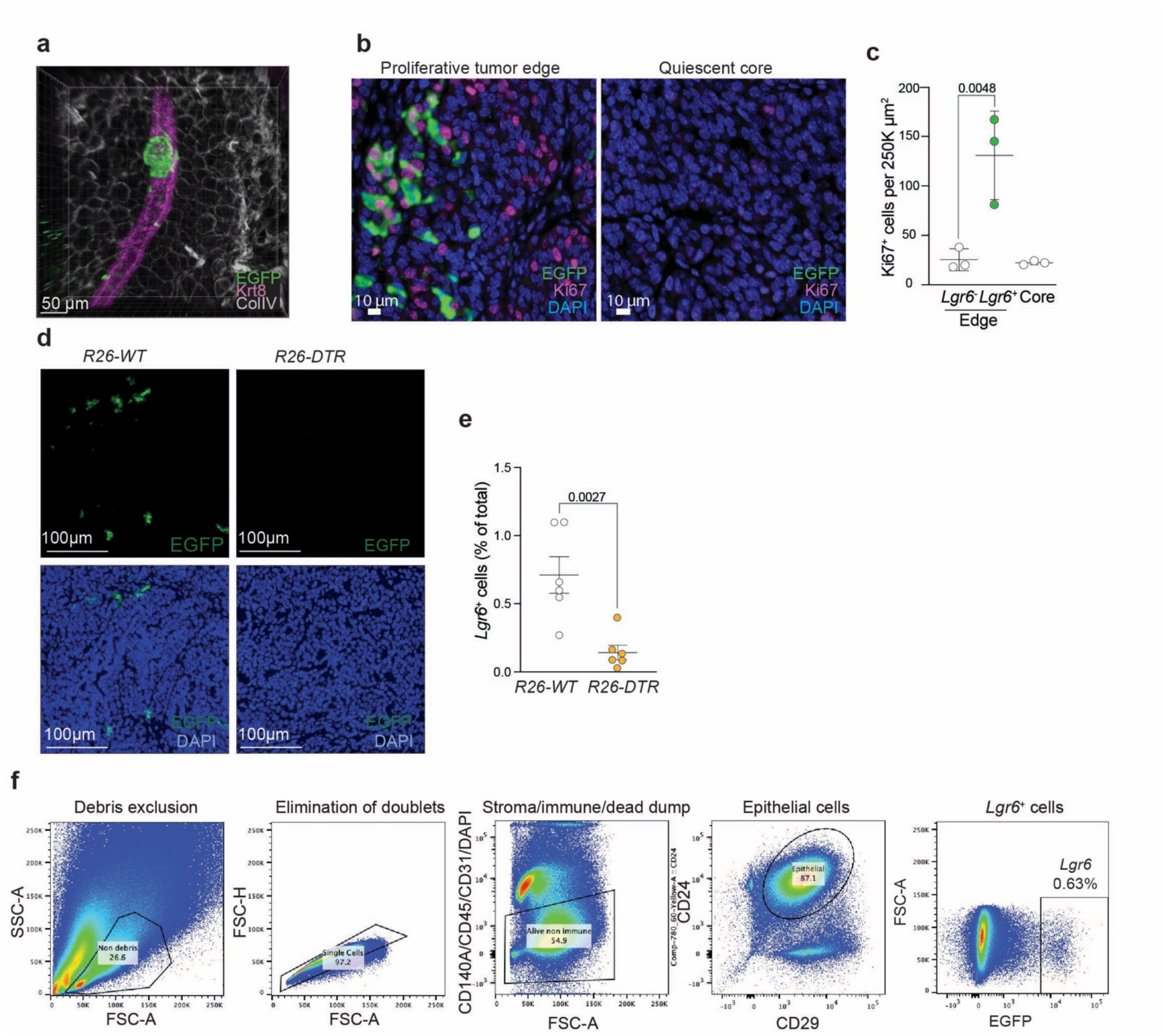
*Lgr6*^+^ cells initiate tumors and proliferate. **a)** 3D immunofluorescence (IF) of a tumor from a 6 week old *PyMT/Lgr6* mouse. EGFP (*Lgr6*^+^ cells) Krt8 (epithelial cells), and collagen IV (ColIV, labels extracellular matrix around adipocytes). Representative image of 3 biological replicates. **b, c**) Ki67^+^ cells in *Lgr6*^-^ or *Lgr6*^+^ regions. Each dot represents a biological replicate (n = 3). One-way ANOVA. **d, e**) IF of GFP in control and Lgr6-ablated tumors. Each dot in **e** represents one biological replicate (n = 6). Unpaired t-test. **f**) Gating strategy to isolate EGFP^+^ (*Lgr6*^+^) and EGFP^-^ (*Lgr6*^-^) tumor cells from MMTV-PyMT tumors using FACS.

**Supplementary Figure 2.**
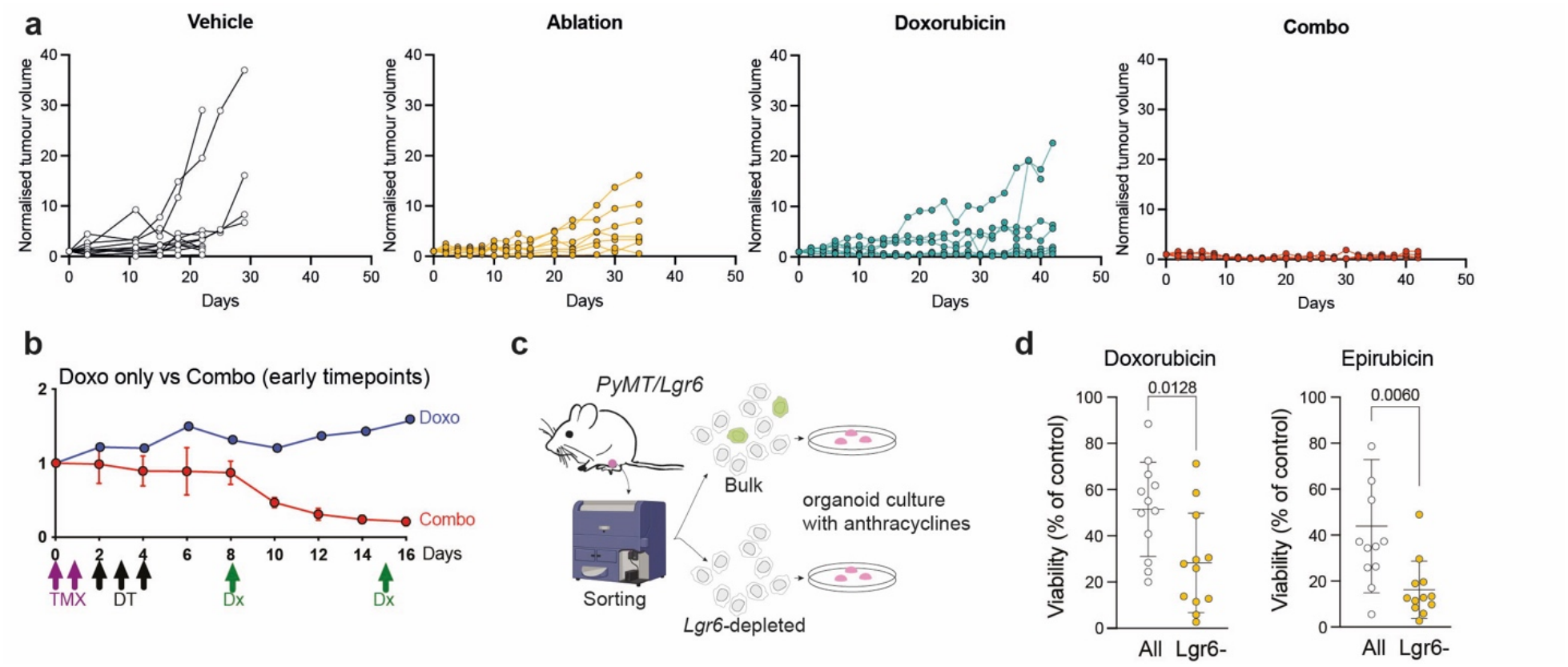
Lgr6^+^ cell elimination sensitizes tumors to anthracyclines. **a**) Individual growth of mice treated with vehicle, tamoxifen and diphtheria toxin (ablation), doxorubicin, or combination therapy. Each line represents one biological replicate (n ≥ 6). **b**) Dynamics of tumor volume at early stages of doxorubicin treatment after ablation. **c**) Schematic of experiment to FACS sort and remove *Lgr6*^+^ cells in PyMT organoid cultures. **d**) Viability (CellTiter-Glo) of *PyMT/Lgr6* organoids including all cells (all) or after removing *Lgr6*^+^ cells (Lgr6^-^) after doxorubicin (left) or epirubicin (right). Each dot represents a technical replicate (well; n = 12 per group). Unpaired t-test.

**Supplementary Figure 3.**
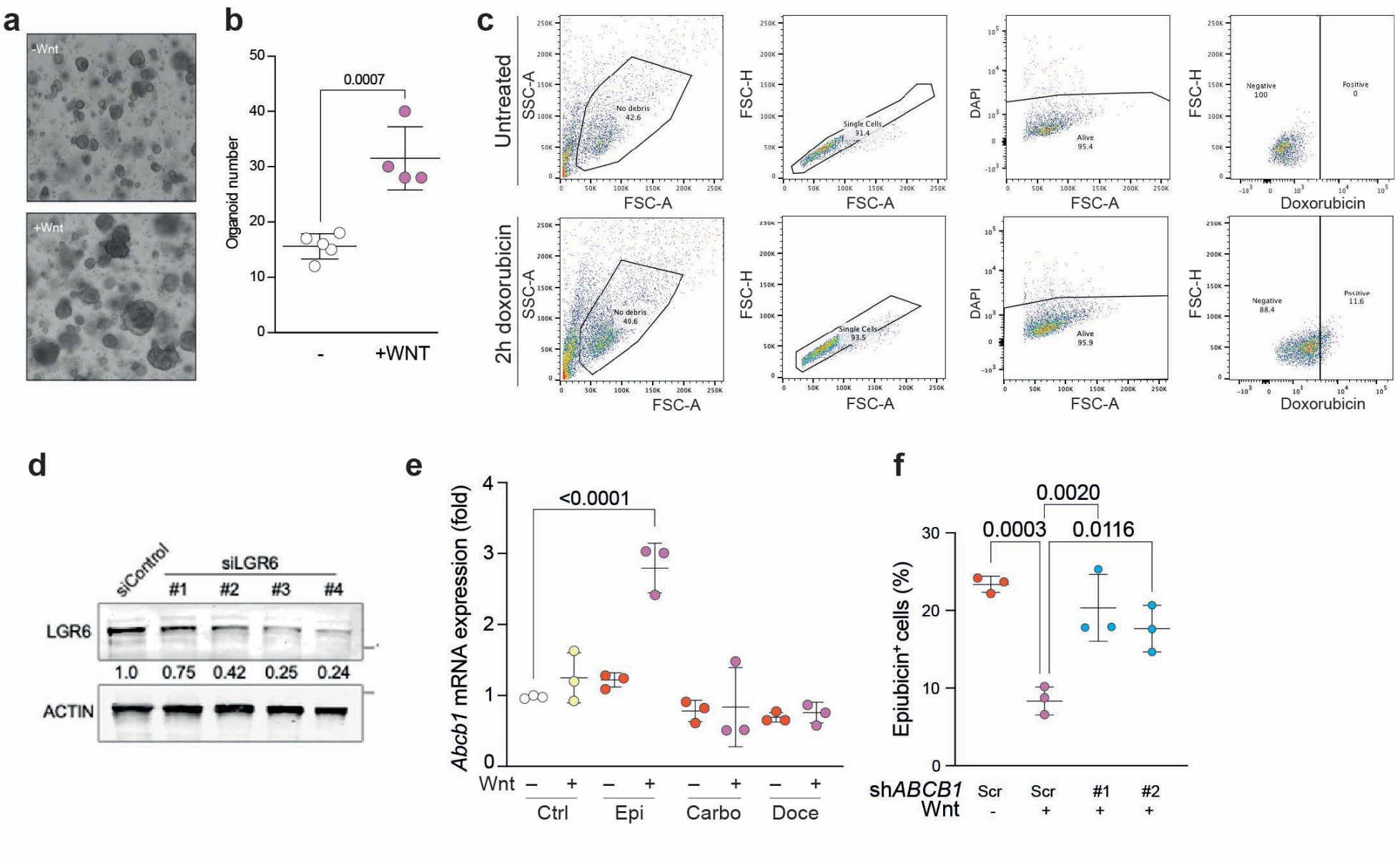
Lgr6 and Wnt impair intracellular anthracycline retention. **a**) bright field images of *MMTV-PyMT* organoid formation cultured for 2 days in the absence or presence of WNT3A and RSPO1 conditioned media. **b**) Quantification of organoid number. Each dot represents a biological replicate (n ≥ 4). Unpaired t-test. **c**) Flow cytometry experiment to analyze doxorubicin^+^ cells after 2h of treatment. Top represents fluorescence minus one (FMO) untreated control. Bottom shows cells treated with 50 nM doxorubicin for 2h. **d**) Western blotting of LGR6 after 72h of treatment with siRNA targeting *Lgr6*. Actin = loading control. **e**) *Abcb1* mRNA levels after treatment of *MMTV-PyMT* organoids with vehicle, epirubicin, carboplatin, or docetaxel in the absence or presence of WNT3A and RSPO1 conditioned media (Wnt). Each dot represents an independent experiment (n = 3). Two-way ANOVA. **f**) Quantification of intracellular epirubicin by flow cytometry after 48h of treatment with scramble shRNA (control) or shRNAs targeting *Abcb1* and 2h of epirubicin. Each dot represents an independent experiment (n = 3). Two-way ANOVA.

**Supplementary Figure 4.**
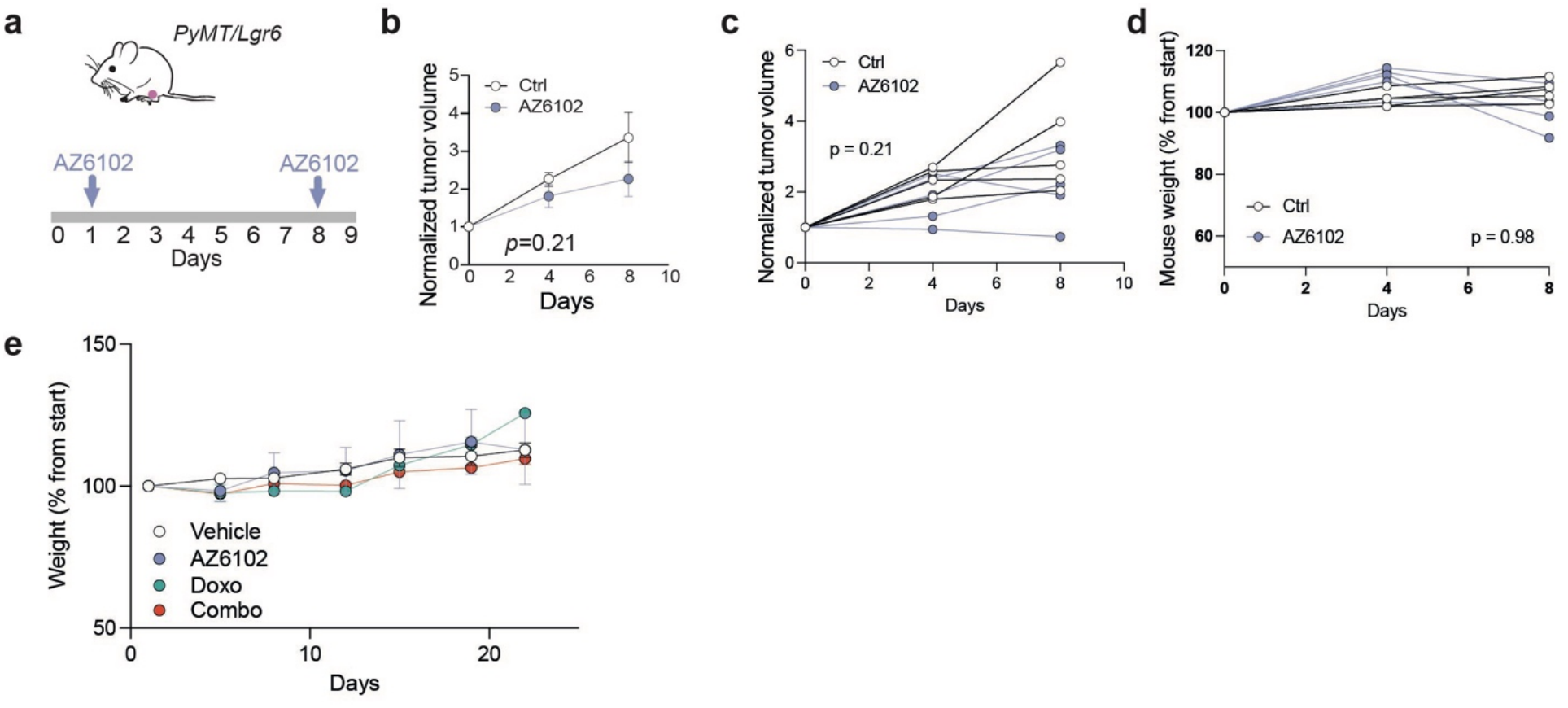
In vivo treatment of AZ6102 and doxorubicin. **a**) Schematic overview of treatment regimen with 25 mg/kg AZ6102 weekly for two consecutive weeks. **b**) Tumor growth of mice treated with vehicle or AZ6102. Each line represents one mouse (n = 5 per group). Unpaired t-test of endpoint. **c**) Monitoring of total body weight throughout treatment with AZ6102 25 mg/kg. Each line represents one mouse (n = 5 per group). **d**) Monitoring of *MMTV-PyMT* mice weight throughout treatment with AZ6102. **e**) Monitoring of *MMTV-PyMT* mice weight throughout treatment with AZ6102 and/, doxorubicin or combination.

**Supplementary Table 1.** antibodies.

| **Antibodies for flow cytometry** | **Concentration** | **RRID** |
|---|---|---|
| CD140A AF BV421 | 1:300 | AB_2728781 |
| CD45 Pacific Blue | 1:300 | AB_493535 |
| CD31 Pacific Blue | 1:300 | AB_10612926 |
| CD24 PE/Cy7 | 1:300 | AB_756048 |
| CD29 AF647 | 1:100 | AB_492832 |
| **Antibodies for FLASH** | **Concentration** | **RRID** |
| TROMA-I (cytokeratin-8) | 1:100 | AB_531826 |
| GFP | 1:100 | AB_305643 |
| Collagen IV | 1:100 | AB_306025 |
| Donkey anti-rat AF647 | 1:100 | AB_2813835 |
| Donkey anti-goat AF546 | 1:100 | AB_2534103 |
| **Antibodies for IF and IHC** | **Concentration** | **RRID** |
| TROMA-1 (cytokeratin 8) | 1:200 | AB_531826 |
| RFP | 1:200 | AB_2209751 |
| GFP | 1:200 | AB_305643 |
| Ki67 | 1:200 | AB_302459 |
| Active β-catenin | 1:200 | AB_309887 |
| γ-H2A.X | 1:200 | AB_2118010 |
| Donkey anti-rabbit AF546 | 1:500 | AB_2534016 |
| Donkey anti-goat AF647 | 1:500 | AB_2535864 |
| Donkey anti-mouse AF594 | 1:500 | AB_2535789 |
| **Antibodies for Western Blotting** | **Concentration** | **RRID** |
| γ-H2A.X | 1:1000 | AB_2118010 |
| Active β-catenin | 1:1000 | AB_309887 |
| β-catenin | 1:1000 | AB_476831 |
| LGR6 | 1:1000 | AB_10896346 |
| β-Actin | 1:10,000 | AB_867494 |
| Anti-rabbit | 1:10,000 | AB_2307391 |
| Anti-mouse | 1:10,000 | AB_2307392 |

**Supplementary Table 2.**
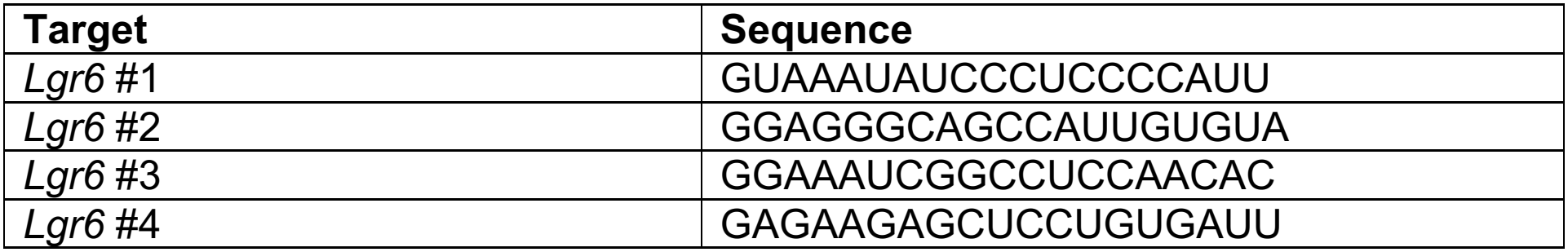
siRNA sequences.

**Supplementary Table 3.**
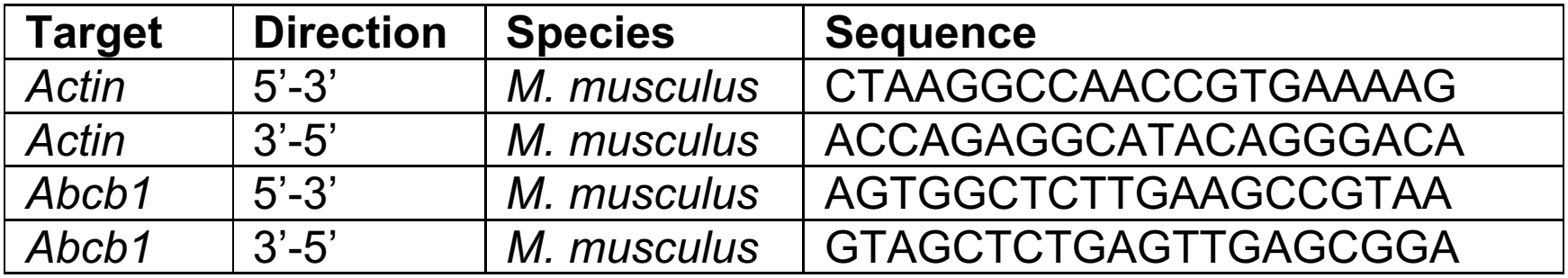
RT-qPCR sequences.

